# Patient-derived antibodies targeting *E. coli* O86-antigen reveal distinct binding epitopes that affect complement-mediated killing

**DOI:** 10.64898/2026.12.29.777427

**Authors:** Kulsum M. Dawoodbhoy, Thijs ten Doesschate, Douwe J. Dijkstra, Maartje Ruyken, Carla J. C. de Haas, Arthur E. H. Bentlage, Gestur Vidarsson, Suzan H.M. Rooijakkers, Bart W. Bardoel

**Author notes:** Corresponding author (BWB).

## Abstract

*Escherichia coli* is a leading cause of bacteraemia worldwide and the rising multidrug resistance increasingly complicates treatment. Monoclonal antibodies (mAbs) show promise as an alternative therapy, especially those that activate the immune system. Antibodies initiate the activation of the complement system leading to uptake by phagocytes and killing via pore formation in the bacterial cell envelope. However, knowledge about which antibody targets potently drive complement-dependent killing of *E. coli* clinical isolates is still incomplete.

We revealed that antibodies from a patient recovering from *E. coli* bacteraemia dominantly target the O86-antigen on the patient strain. Using a target-agnostic approach, we isolated memory B cells and identified 40 unique mAbs recognising the *E. coli* surface. Notably, all mAbs targeted the *E. coli* O86-antigen, however, bound to different O86-expressing *E. coli* strains with varying efficiencies. All mAbs recognise polymerised O86-antigen, but only a subset of antibodies also recognised a single-repeat O-antigen. On *E. coli* strains expressing polymerised O-antigen chains, mAbs targeting polymerised O86 activated complement more potently than those recognising the single-repeat unit. The reverse phenotype was observed on a strain with short-O-antigen. Antibodies that activated the complement also triggered formation of MAC pores leading to bacterial killing.

These findings show that a patient can produce antibodies that recognise different forms of the O86-antigen, which are not present on all O86-expressing strains. We further show that epitope specificity within a single O-antigen serogroup shapes antibody-mediated complement activation and bacterial killing, which may inform the development of *E. coli* immunotherapy.

**Author Summary:** *E. coli* can cause severe infections that are difficult to treat due to the rise in antibiotic resistance. Boosting the immune system of the host by giving monoclonal antibodies is a potential strategy to fight *E. coli* infections. Antibodies can activate the complement system leading to the labelling of bacteria for uptake by neutrophils and the formation of pores leading to bacterial killing. In our study we selected bacterium specific B cells from a patient that recovered from bacteraemia to produce monoclonal antibodies. The antibodies that we retrieved target the O86-antigen, a highly abundant structure on the outer membrane of *E. coli*. We observed that the identified antibodies differ in their recognition of O86 expressing *E. coli* strains. We found that the polymerisation of the O86-antigen forms the basis of the difference in strain recognition. The level of antibody binding correlated with complement activation and complement-mediated bacterial killing. Our study shows that antibodies against the O86-antigen differ in binding and functional activity to *E. coli* O86-expressing strains. This contributes to the understanding of antibody dependent complement activation on *E. coli* strains, which helps the development of monoclonal based antibody therapies against *E. coli*.

## Introduction

*Escherichia coli* is a leading cause of community- and hospital-acquired sepsis and bacteraemia in high-income countries (1,2). Extraintestinal pathogenic *E. coli* (ExPEC) drives most urinary tract infections, the majority of adult bacteraemia cases, and severe neonatal meningitis (1,2). Despite available antibiotics, invasive disease carries ∼11–13% mortality, and rising multidrug resistance limits treatment options, underscoring the need for alternative therapies (2).

In healthy individuals, the human immune system efficiently protects the host against invading bacteria. The complement system plays a central role in the immune defence against bacteria. Complement proteins trigger a proteolytic cascade that can directly clear Gram-negative bacteria via the formation of membrane attack complex (MAC) pores and promotes bacterial killing by human phagocytes (3–5). Antibodies efficiently activate the complement system via the classical pathway. Surface-bound antibodies recruit C1q to the bacterial surface promoting C3 convertase formation, which generates the opsonin C3b (6). At high surface densities of C3b, the C3 convertase transitions to a C5 convertase, producing C5b and anaphylatoxin C5a (7,8). C5a recruits and activates phagocytes, promoting uptake and bacterial killing (9,10). C5b initiates the sequential assembly of C6, C7, C8 and multiple copies of C9 to form a MAC pore in the bacterial outer membrane which ultimately results in bacterial killing (11–13). Antibodies activate the complement cascade with varying potency. IgM activates complement efficiently because its pentameric structure engages multiple C1q globular heads simultaneously, whereas IgG requires clustering into hexameric platforms to achieve efficient C1q engagement (14–16).

*E. coli* expresses multiple surface structures that can be targeted by antibodies. LPS is a highly abundant surface structure that consists of a membrane-anchored lipid A component attached to core oligosaccharides topped with an O-antigen polysaccharide repeat unit. The O-antigen can protect the bacterium against complement-mediated lysis by hindering MAC insertion into the outer membrane and recruiting host complement regulators (17,18). The *E. coli* O-antigen is highly variable with over 180 different described O-antigen types (19,20). High diversity of the O-antigen can help *E. coli* to prevent recognition by neutralising antibodies. Despite this diversity, O25b alongside four other O-serotypes (O2, O6, O1, O75) account for ∼50% of the *E. coli* bacteraemia cases worldwide (19). Current efforts have been focused on a 9-valent *E. coli* O-antigen vaccine, demonstrating highly immunogenic responses (21–23). However, the vaccine showed insufficient efficacy against invasive *E. coli* disease (21). Monoclonal antibody (mAb) therapy could be an alternative approach. Previous studies show that antibodies against *E. coli* differ in their capacity to activate complement and induce killing (24–26). However, it is unclear which characteristics of an antibody drive potent clearance of *E. coli* by the complement system. This knowledge would be important for the development of complement-mediated mAb therapies against *E. coli*.

Memory B cells express surface-bound antibodies as B cell receptors and upon activation, can become antibody-expressing cells (27). Advances in single-cell technologies now enable sequencing of B-cell receptors (BCRs) from antigen-specific B cells to discover mAbs against infectious diseases. This approach has been highly effective for generating recombinant antibodies against viral antigens (28–31) and is also applied for bacterial antigens (32,33). In this approach, bacterium-specific memory B cells are identified by staining with fluorescent bacteria, followed by single-cell sorting to recover paired variable heavy- and light-chain BCR sequences (33). Using B cells from patients recovered from a recent infection is particularly advantageous, due to the higher levels of circulating antigen-specific memory B cells. This increases the likelihood of isolating clones against the infecting strain’s surface antigens (34–36).

In this study we aimed to identify and characterise antibodies against *E. coli* that induce complement activation and bacterial killing. Focusing on a patient recovering from *E. coli* bacteraemia, we show that the dominant serological response is directed against the O86-antigen of the infecting strain. To study the antibody response in detail, *E. coli*-specific B cells of the patient were single-cell sorted to produce recombinant mAbs. We isolated 40 unique mAbs that bind the *E. coli* surface and found that all of them target the O86-antigen. These antibodies fall into two groups based on epitope specificity: one that recognises only the polymerised, repeating-unit form of O86, and another that recognises both polymerised and single-repeat O86 antigen. Functional analyses showed that the capacity to bind the O86-antigen drives complement activation and MAC-dependent killing on different *E. coli* strains. Together, these findings contribute to our understanding of O-antigen as an antibody-target that induces complement-mediated bacterial killing.

## Results

### Patient with *E. coli* bacteraemia predominantly produces antibodies against the O-antigen of the infecting strain

To identify antibodies targeting the *E. coli* surface, we selected patients recovering from *E. coli* bacteraemia. PBMCs, serum, and clinical isolates from these patients were collected at least three weeks after infection (37). We focused our analyses on a patient infected with a O86 serotype, one of the top 15 prevalent O-serotypes (1.4% of isolates) (19). To confirm that the selected patient mounted a robust antibody response, we assessed antibody binding by incubating patient serum with the infecting strain and stained for surface-bound antibodies using flow cytometry. In comparison with pooled normal human serum (NHS), patient serum exhibited over 70-fold IgG and 6-fold increased IgM binding to the *E. coli* surface (Fig. 1a, b), demonstrating that the patient developed specific antibodies against the infecting strain. Previously, we observed for *Klebsiella pneumoniae* that O-antigen was a dominant target of surface-specific antibodies (33). To test whether the bacterium-specific antibodies of the patient target the O-antigen, we generated an O-antigen deficient mutant by deletion of the *waaL* gene (O-antigen ligase) in the patient isolate. Upon incubation with patient serum, antibody binding was decreased over 30-fold to the O-antigen mutant compared to the wild-type, indicating that most antibodies were directed against the O-antigen (Fig. 1c). To determine if serum antibodies from the patient specifically target the O86-antigen, the binding to other O86-genotyped *E. coli* isolates was tested. Patient’s serum antibodies potently bound to the EcO86_2 strain, however showed a much lower binding to EcO86_3 and EcO86_4 (Fig. 1d). Together, these data show that the selected *E. coli* bacteraemia patient developed specific antibodies against the O86 antigen. This supports the use of this patient’s B cells for isolating a variety of *E. coli*-specific antibodies.

**Figure 1.**
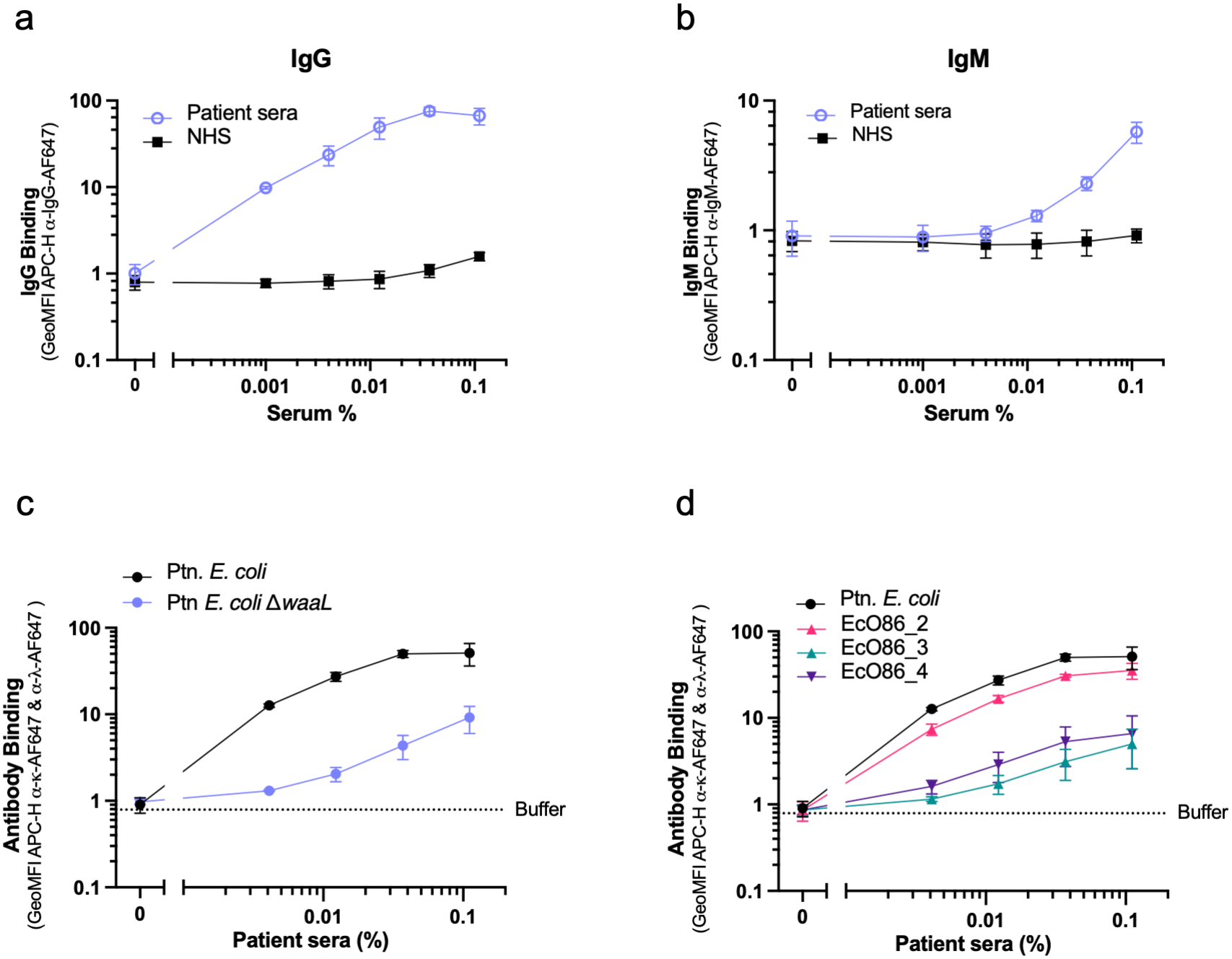
The patient with E. coli bacteraemia produces antibodies directed predominantly against the O-antigen of the infecting strain. (a, b) The patient E. coli isolate was incubated with a concentration range of patient serum or pooled normal human serum (NHS) for 30 min at 4 °C and surface-bound (a) IgG or (b) IgM was measured by flow cytometry. (c) The patient isolate and its O-antigen-deficient mutant (waaL-KO) or (d) the patient isolate and three other O86 isolates (EcO86_2, EcO86_3 and EcO86_4) were incubated with a concentration range of patient serum for 30 min at 4 °C and surface-bound kappa and lambda light chains were measured by flow cytometry. (a-d) The geometric mean fluorescence intensity (GeoMFI) of the bacterial population was determined by flow cytometry. Data represent the mean ± SD of three independent experiments.

### Selection of *E. coli*-specific B cells identifies 40 antibodies targeting the O86 antigen

To identify *E. coli*-specific antibodies, we selected human B cells that bound fluorescently labelled *E. coli* via its BCR. The patient isolate was fluorescently labelled in two colours to enrich for bacterium-specific B cells to reduce false-positive events (Fig. 2a) (28,33). PBMCs of the patient and pooled healthy donors were isolated from blood and stained with fluorescently labelled bacteria. Flow cytometry revealed no dual-positive population for healthy donor B cells, indicating a low frequency of *E. coli-*specific B cells in healthy individuals (Fig. S1a). In contrast, flow cytometry with patient B cells revealed a distinct dual-positive B cell population with higher fluorescence intensity for both fluorochromes than single-positive cells (Fig. S1b). The dual-positive population was enriched for IgG-expressing cells and classical memory B cells, indicating class switching and affinity maturation (Fig. 2b). We single-cell sorted this cell population and amplified paired heavy- and light-chain variable regions (VH and VL, respectively) by RT–PCR. We cloned the recovered variable regions into IgG1 and IgM expression vectors to express recombinant antibodies in Expi293F cells. Cell supernatants were screened for antibody binding to the patient isolate by flow cytometry. When expressed as IgG, 21.6% of clones bound the isolate (Fig. 2c). Expression of the same variable regions as IgM increased this proportion to 69.3% (Fig. 2c-d). This suggests that IgM conversion improves detection of weakly binding clones during screening. Binding to the O-antigen mutant was undetectable for both IgG and IgM, indicating that all identified antibodies recognise the O-antigen (Fig. 2c-d).

**Figure 2.**
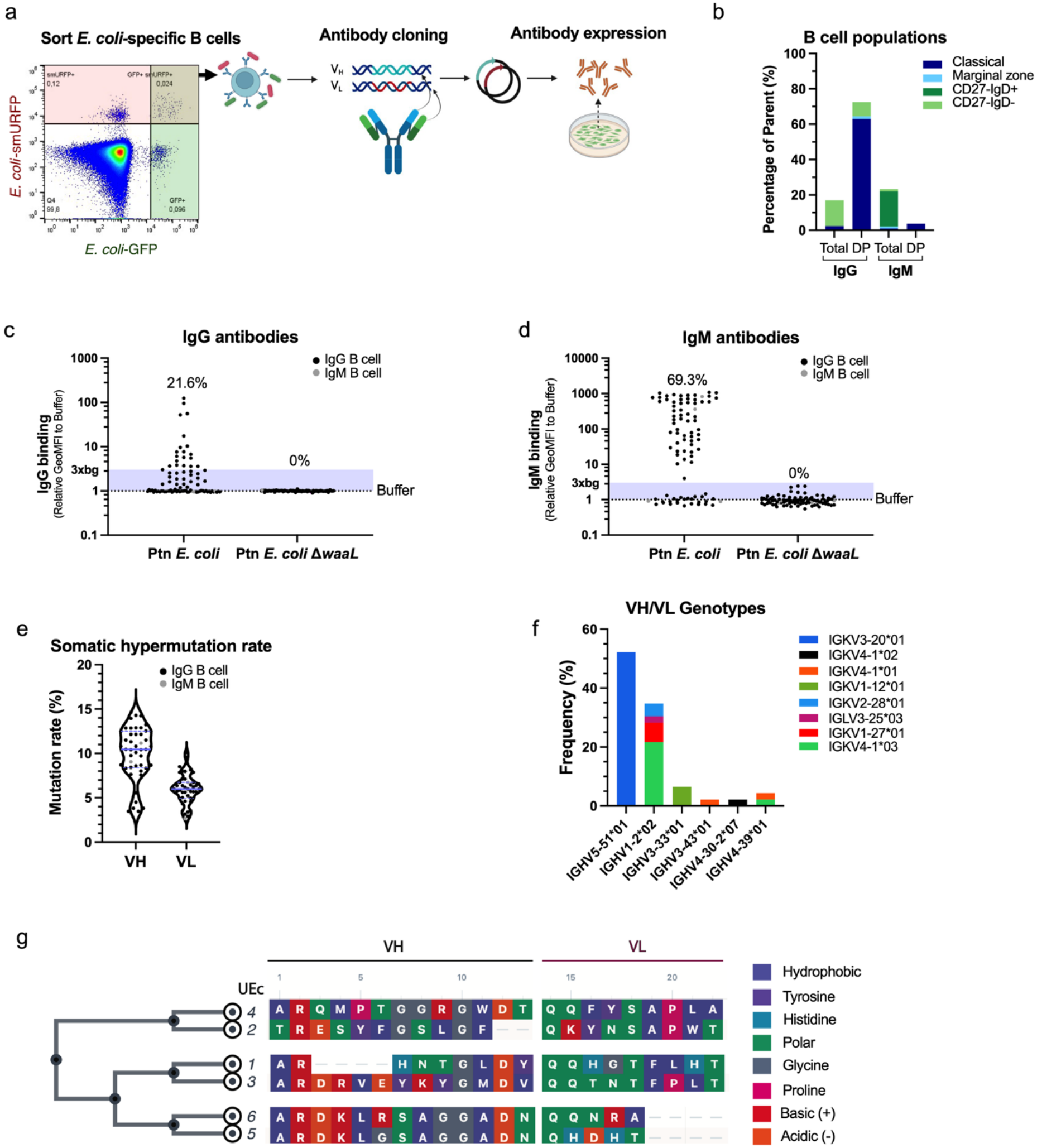
Dual staining of patient B cells with the patient isolate identifies 46 O86-specific antibody sequences. (a) Schematic of the B cell selection and antibody generation workflow. Patient B cells that bound the patient E. coli isolate expressing GFP and the same isolate expressing RFP or smURFP were identified by flow cytometry and sorted as single cells. Heavy and light chain variable regions (VH and VL) were amplified by RT-PCR and cloned into expression vectors for recombinant expression in Expi293F cells. (b) The dual-bacterium positive B cell and total B cell populations were plotted for the frequency of classical memory (CD27+IgD−), and marginal zone-like (CD27+IgD+) for IgG and IgM B cells separately of sort 2. (c, d) The patient isolate and its waaL-KO were incubated for 30 min at 4 °C with (c) 2% Expi293F supernatant containing IgG or (d) 3% Expi293F supernatant containing IgM. Antibody binding was measured by flow cytometry. Data show the GeoMFI from a single screen of 88 clones from sort 2. (e-g) VH and VL sequences of clones that bound the patient isolate were analysed for (e) somatic hypermutation rate and (f) frequency of heavy and light chain immunoglobulin V gene combinations. (g) Amino acid sequence alignment and phylogenetic tree of the VH and VL regions of the six antibodies (UEc1-6) selected for functional characterisation, generated with Phylogeny v2.0.

Next, we sequenced the variable regions of the antibodies that recognised the infecting strain and retrieved 46 paired heavy- and light-chain sequences, of which 40 had paired unique clonotypes (Fig. S1c-d, Table S1). Somatic hypermutations were detected in all 46 VH/VL sequences, indicating antigen-driven affinity maturation (Fig. 2e, Fig. S1e-f). The repertoire was dominant for IGHV5-51*01 paired with IGKV3-20*01 light chain genotypes (52%), and IGHV1-2*02 paired with various VL genotypes (35%) (Fig. 2f, Table 1, Table S1). For further functional analysis, we selected six antibodies with unique heavy and light chain pairs that differed at least one amino acid in their CDR3s heavy- and light-chain (Fig. 2g, Table 1). We expressed these antibodies as IgGs, reflecting their IgG B-cell origin.

**Table 1.** Antibody B cell origin and genotype

| **Antibody name** | **Heavy chain** |  |  | **Light chain** |  | **Derived from B cell type** |
|  | **V gene** | **D gene** | **J gene** | **V gene** | **J gene** |  |
|---|---|---|---|---|---|---|
| **UEc<sub>O86</sub>-1** | IGHV5-51*01 | IGHD5-18*01,IGHD5-5*01 | IGHJ4*02 | IGKV3-20*01 | IGKJ2*01 | IgG |
| **UEc<sub>O86</sub>2** | IGHV1-2*02 | IGHD3-10*01 | IGHJ1*01, IGHJ4*02, IGHJ4*03 | IGKV1-27*01 | IGKJ1*01 | IgG |
| **UEc<sub>O86</sub>3** | IGHV3-33*01 | IGHD3-16*01 | IGHJ6*02 | IGKV1-12*01, IGKV1-12*02, IGKV1D-12*02 | IGKJ4*01 | IgG |
| **UEc<sub>O86</sub>4** | IGHV4-30-2*07, IGHV4-30-4*01, IGHV4-30-4*10 | IGHD7-27*01 | IGHJ5*02 | IGKV4-1*02 | IGKJ1*01 | IgG |
| **UEc<sub>O86</sub>5** | IGHV1-2*02 | IGHD6-19*01 | IGHJ4*02 | IGKV4-1*03 | IGKJ4*01 | IgG |
| **UEc<sub>O86</sub>6** | IGHV1-2*02, IGHV1-2*06 | IGHD3-10*02 | IGHJ4*02 | IGKV4-1*03 | IGKJ3*01,IGKJ4*01 | IgG |

Together, we demonstrate that bacterium-specific B cells of the patient produce antibodies directed against the O-antigen. This shows that O-antigen-specific antibody levels in patient serum reflect the corresponding B cell response.

### *E. coli* mAbs target the O86-antigen with differing affinities

The six selected O86 antibodies (named UEc1, UEc2, UEc3, UEc4, UEc5 and UEc6) were expressed as IgG1 in larger-scale and purified for further characterisation. First, we used flow cytometry to compare the binding efficiencies to the patient *E. coli* isolate in a dose-dependent manner. UEc3 bound at least 10-fold more efficiently than the other antibodies and approximately 300-fold more efficiently than UEc6, the weakest binder (Fig. 3a). Binding to the O-antigen deficient mutant was undetectable for all antibodies, indicating that binding depends on O-antigen expression (Fig. 3b). Additionally, we observed that some antibodies induced aggregation of the patient isolate, however this was for a minority of detected events (Fig. S2a-b).

**Figure 3.**
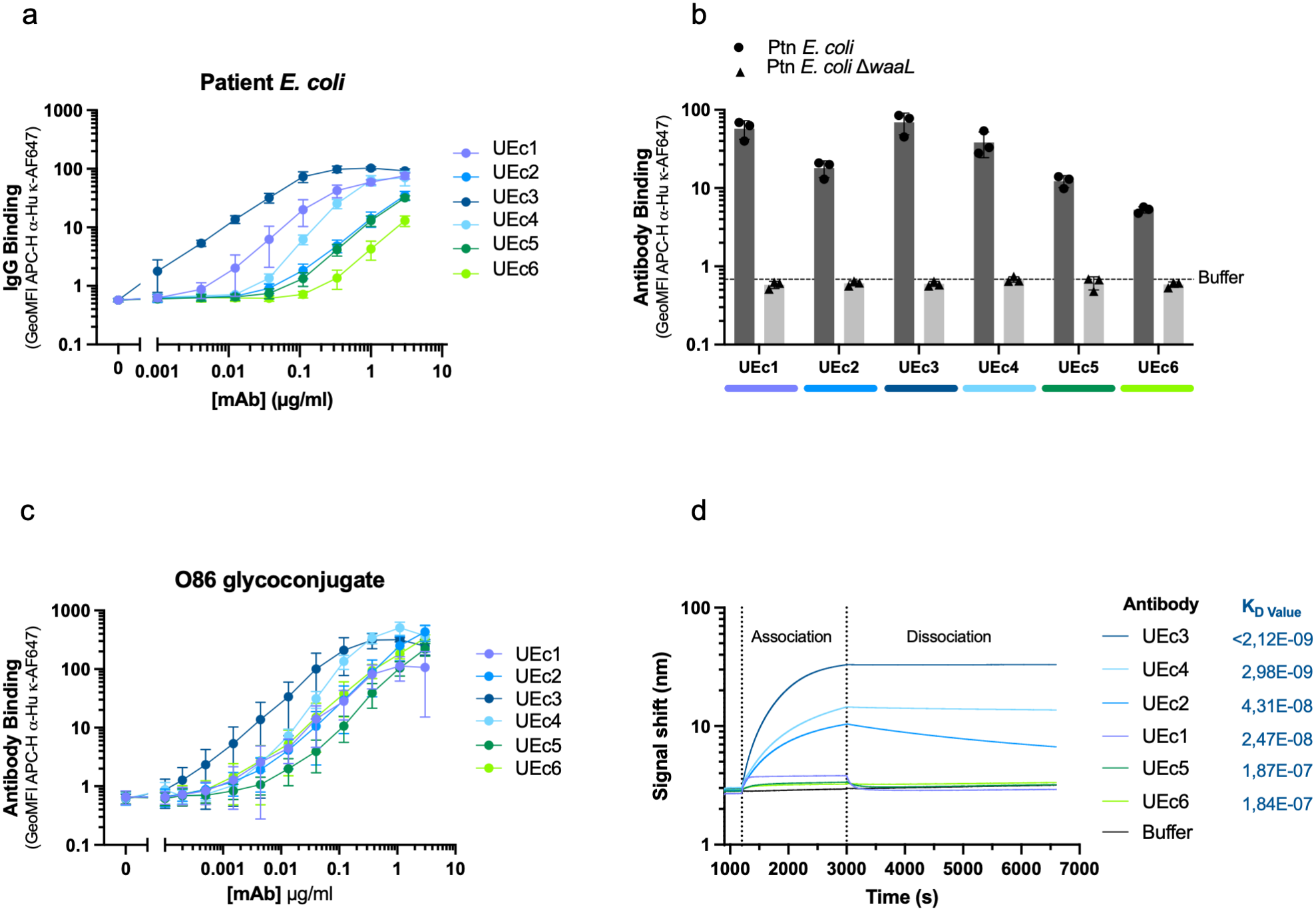
UEc antibodies target the O86 antigen with different binding affinities. (a) The patient E. coli isolate was incubated with a concentration range of UEc1-6 IgGs for 30 min at 4 °C and surface-bound antibody binding was measured by flow cytometry. (b) The patient isolate and the waaL-KO were incubated with 1 µg/ml of UEc1-6 IgG for 30 min at 4 °C and antibody binding was measured. (c) O86 glycoconjugate captured on magnetic beads via its His-tag was incubated with a concentration range of UEc1-6 IgGs for 30 min at 4 °C. Antibody binding was measured by flow cytometry. (d) Binding of UEc1-6 IgGs to O86 glycoconjugate was measured by biolayer interferometry. Streptavidin sensors were loaded with 5 µg/ml biotinylated O86 glycoconjugate for 600 s and dipped into 5.3 µg/ml of one of the UEc1-6 IgGs, and association was measured for 1800 s. Sensors were then transferred to PBS+ and dissociation was measured for 3600 s. Mean dissociation constant (K_D_) values across antibody concentrations tested are depicted. For UEc3, K_D_ at 11.9 µg/ml is depicted. Flow cytometry data are shown as GeoMFI of the bacterial population. (a-c) Data represent mean ± SD of three independent experiments.

*E. coli* O-antigens are structurally diverse polysaccharides that differ in their sugar composition, order of those sugars and glycosidic linkages between sugars, and branching and linkage between successive repeating units (20). Nevertheless, since structurally related O-antigens can share epitopes and yield serological cross-reactions, as reported for O62 and O68 (38), we assessed their reactivity against other *E. coli* and *K. pneumoniae* O-types. None of the O86-antigen antibodies bound to other *E. coli* O-antigens (Fig. S2c). Similarly, no binding was detected to *K. pneumoniae* strains expressing distinct O-antigens (Fig. S2c). This shows that UEc1-6 antibodies do not cross-react with the tested *E. coli and K. pneumoniae* O-antigens. The O86-antigen has been reported to have high blood group B reactivity and weak blood group A activity (39) and structural similarity to human blood group B antigens, due to a similar oligosaccharide epitope (40,41). We therefore tested whether UEc1, UEc2, and UEc5 would cross-react with erythrocytes from human blood groups A, B and O by surface plasmon resonance. None of the antibodies cross-reacted with human blood group antigens (Fig. S3d).

To confirm that the antibodies recognise the O86 antigen, we generated a O86 polysaccharide glycoconjugate. To produce the glyconjugate, we introduced *C. jejuni* PglB and His-tagged AcrA (carrier protein) into the O-antigen deficient mutant (Δ*waaL*) patient strain (42). The purified glycoconjugate showed a typical O-antigen ladder pattern by silver staining (Fig. S2e). We captured the glycoconjugate on beads via its His-tag, to assess antibody binding by flow cytometry. All six IgGs bound to O86-coated beads, with UEc3 showing the highest signal consistent with binding to the O86-antigen in its native context on the patient isolate (Fig. 3c). Although, the differences in binding between antibodies to O86 glycoconjugate were smaller than compared to the patient strain. To determine the affinity of the antibodies against the O86 glycoconjugate, we immobilized the O86 glycoconjugate on a sensor followed by exposure to serial dilutions of each IgG. Antibody association and dissociation profiles were monitored in real time to quantify binding kinetics and determine apparent KD values using biolayer interferometry. In line with binding to beads and bacteria detected with flow cytometry, UEc3 showed the strongest association signal compared to the other antibodies (Fig. 3a, c, d). The remaining five antibodies displayed ∼3 to 10-fold lower association signals than UEc3 (Fig. 3d). Dissociation constant (KD) values were calculated across antibody concentrations (Fig. S2f), and the average was depicted (Fig. 3d). For UEc3, there was minimal dissociation from the sensor, therefore we report the KD at lowest mAb concentration tested (Fig. S2f). Together, these data show that all six antibodies bind the *E. coli* O86-antigen, but with different binding affinities.

### *E. coli* mAbs bind to distinct epitopes on the O86 antigen

We next tested whether the six O86-specific antibodies also bind other O86-genotyped *E. coli* isolates. EcO86_2, EcO86_3, and EcO86_4 were incubated with a serial dilution of each antibody and surface-bound antibody was measured using flow cytometry (Fig. 4a-c). All antibodies bound EcO86_2 with a binding efficiency comparable to that on the patient isolate (Fig. 3a, Fig. 4a). Binding to EcO86_3 followed the same pattern (Fig. 4b), whereas the binding pattern of most antibodies to EcO86_4 was different (Fig. 4c). UEc5 and UEc6 bound most strongly to EcO86_4, however, the remaining antibodies (UEc1-4) showed reduced binding to EcO86_4 compared to the other three O86 isolates. We wondered whether differences in O-antigen length would explain the distinct binding patterns of the anti-O86 antibodies against the various O86 isolates. Therefore, we analysed LPS from the patient isolate, EcO86_2, EcO86_3, EcO86_4, and the O-antigen-deficient mutant (Δ*waaL*) by SDS–PAGE and silver staining. The O-antigen mutant displayed a 12 kDa band, representing an LPS core lacking O-antigen (Fig. 4d). In contrast, the patient isolate, EcO86_2, and EcO86_3 showed O-antigen ladders extending to ∼75 kDa in ∼3 kDa increments, consistent with LPS carrying increasing numbers of O-antigen repeats (Fig. 4d). EcO86_4 showed a band ∼3 kDa above the O-antigen mutant, representing one O-antigen repeat (Fig. 4d). To assess whether O-antigen length determines recognition by O86 antibodies, we analysed antibody binding to the bacterial lysates by western blot. Based on staining pattern, the antibodies can be divided into two groups. Group 1 antibodies preferentially recognised polymerised O-antigen chains (∼15–75 kDa) of the patient isolate, EcO86_2, and EcO86_3 (Fig. 4e, f). Group 2 antibodies recognised both the single-unit (15 kDa) and polymerised-chain forms, although UEc5 bound the single-unit form more strongly than the polymerised O-antigen (Fig. 4e, f). Notably, Group 2 antibodies did not recognise the single unit of the patient isolate, which carries an R3 LPS core, whereas the other isolates carry an R4 core (Table S2). This may suggest that the R3 core interferes with Group 2 antibody binding. To validate the staining patterns, we performed a western blot using the O86 glycoconjugates. O86 glycoconjugates were recognised by all antibodies with similar binding phenotypes to those on bacterial lysates, except for UEc1, which did not stain the O86 glycoconjugate (Fig. S3). Group 2 antibodies preferentially recognised the short O-antigen form in the glycoconjugate comparable to our observation with bacterial lysates (Fig. 4e, Fig. S3). In sum, these findings show that O86-specific antibodies recognise distinct epitopes within the O-antigen. Group 1 antibodies require multiple O-antigen repeats, whereas Group 2 antibodies prefer a single O-antigen unit, explaining their differential binding across O86 isolates.

**Figure 4.**
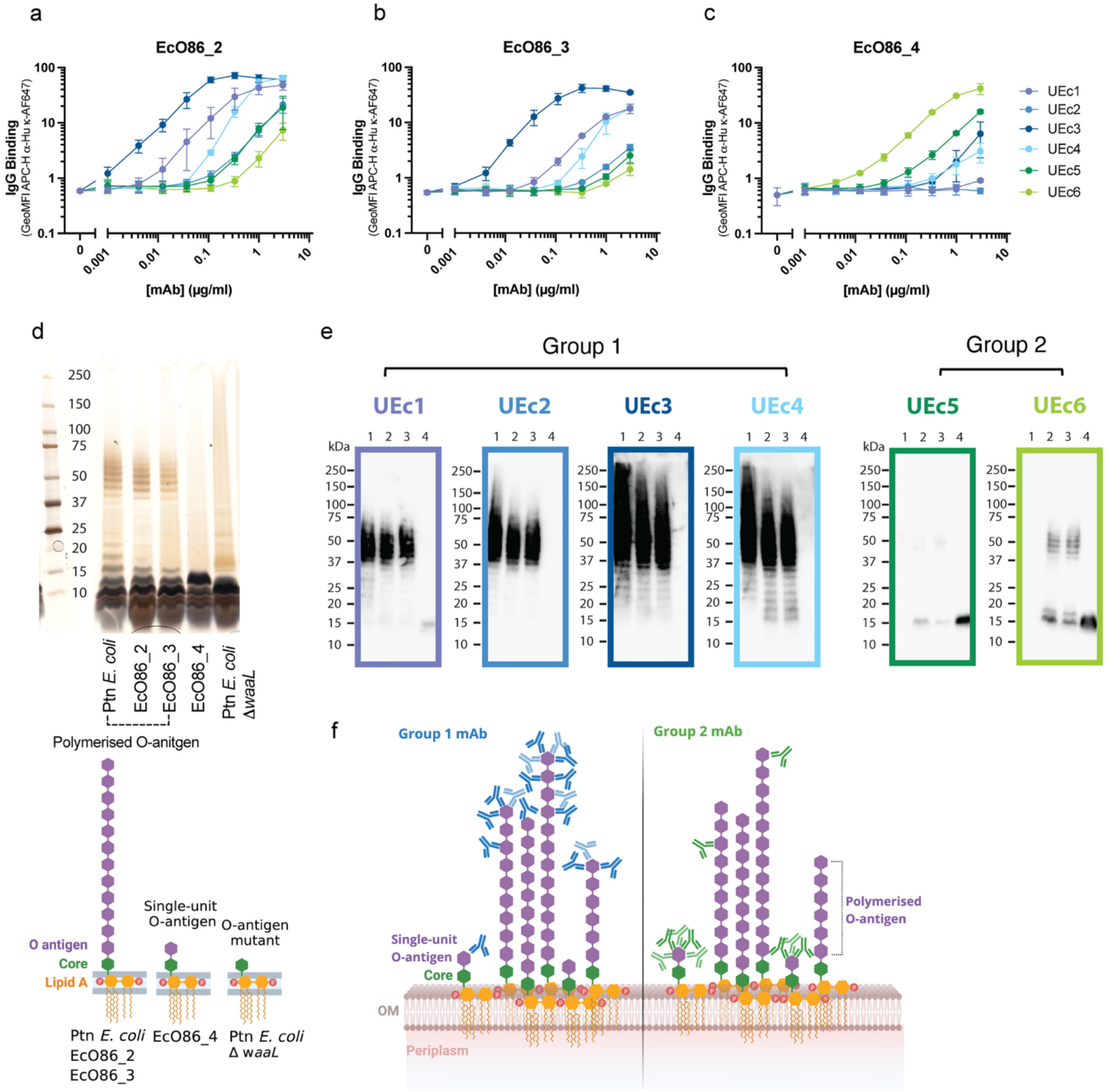
UEc antibodies bind multiple O86 isolates and recognise distinct epitopes within the O86 antigen. (a-c) Bacterial strains (a) EcO86_2, (b) EcO86_3 and (c) EcO86_4 were incubated with a concentration range of UEc1-6 IgGs for 30 min at 4 °C. IgG binding to bacteria was measured by flow cytometry. (d, e) Proteinase K-treated lysates of lanes 1-4: the patient (lane 1) E. coli isolate, (lane 2) EcO86_2, (lane 3) EcO86_3 and (lane 4) EcO86_4 were separated by SDS-PAGE on a 4-20% Tris-glycin gel. In (d), the patient isolate waaL-KO was included. (d) LPS was visualised by silver staining. The lower panel illustrates LPS of the different strains focussed on O-antigen length. (e) LPS was visualised by western blotting with 3 µg/ml UEc IgGs. Group 1 (UEc1-4) and Group 2 (UEc5-6) antibodies are indicated. (f) Illustration of Group 1 and Group 2 antibodies binding patterns across polymerised and single-unit O-antigens on a bacterial surface. (a-c) Data represent mean ± SD of three independent experiments and representative of (d) two or (e) three independent experiments.

### Antibody-mediated complement activation is epitope and affinity driven

Antibodies target different bacterial antigens, which differ in their potential to activate the complement system (33). Since O86-specific antibodies recognise different epitopes of the O-antigen we wondered if this influences activation of the complement system. To test this, antibodies were incubated with bacteria in normal human serum depleted of O86 antibodies (O86-dNHS) as a complement source (Fig. S4a), and surface deposition of C3b was quantified by flow cytometry. All O86-antibodies induced C3b deposition above background to varying levels except UEc6 on the patient isolate (Fig. 5a). To determine whether this reflected impaired initiation of the classical pathway, we measured C1q deposition by incubating bacteria with antibodies in the presence of C1q. Antibody-mediated C1q deposition mirrored C3b deposition, indicating that differences in C3b deposition arise at the level of C1q engagement (Fig. 5b). IgG can drive phagocytosis via C3b, which is recognised by complement receptors on phagocytes, or by engaging FcγR directly. We tested whether the O86 antibodies induce phagocytosis of GFP-labelled patient isolate by human neutrophils in the presence of O86-dNHS. Antibodies induced phagocytosis in a dose-dependent manner that mirrored the C3b deposition results (Fig. 5c). Blocking FcγR mediated effector functions with FLIPr-like (43), which binds to Fcγ receptors, confirmed that phagocytosis was complement-dependent (Fig. S4b). In the absence of complement four out of six antibodies triggered FcγR-mediated phagocytosis (Fig. S4c).

**Figure 5.**
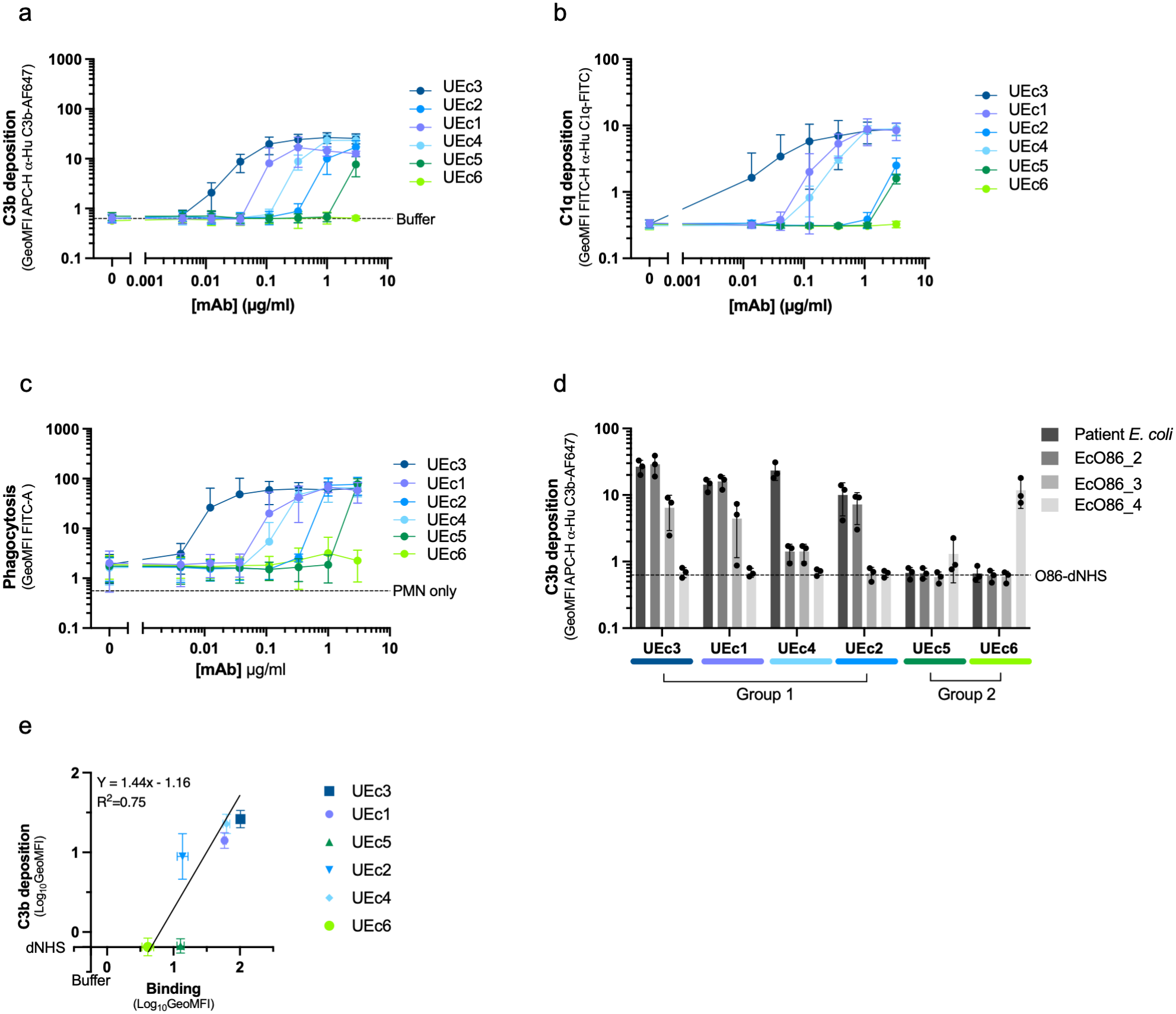
Antibody-mediated complement activation and phagocytosis correlate with the level of antibody binding. (a) The patient E. coli isolate was incubated for 30 min at 37 °C with 1% O86-dNHS and a concentration range of UEc1-6 IgG. Bacteria were washed and stained with anti-human C3b-A647 to measure C3b deposition on bacteria by flow cytometry. (b) The patient isolate was incubated with 4.3 nM C1 and a concentration range of UEc1-6 IgG for 30 min at 4 °C. C1q on bacteria was detected using anti-human C1q-FITC using flow cytometry. (c) GFP-expressing patient isolate was incubated with 1% O86-dNHS and a concentration range of UEc1-6 IgG for 15 min at 37 °C. Freshly isolated human neutrophils were then allowed to phagocytose opsonised bacteria for 15 min at 37 °C. Phagocytosis was quantified by measuring the GFP signal of the neutrophil population via flow cytometry. (d) The patient isolate, EcO86_2, EcO86_3 and EcO86_4 were incubated with 1% O86-dNHS and 1 µg/ml of UEc1-6 IgG for 30 min at 37 °C. C3b deposition on bacteria was measured by analysing the GeoMFI of anti-human C3b-A647 using flow cytometry. (e) Correlation between binding of antibodies UEc1-6 and C3b deposition to the patient isolate at 1 µg/ml. C3b deposition was performed in 1% O86-dNHS for 30 min at 37 °. The R^2^ value was determined by linear regression of log-transformed GeoMFI values. The x axis is set at the level of the buffer control and the y axis at the level of the O86-dNHS control. (a-e) Flow cytometry data are shown as GeoMFI of the (a-b, d-e) bacterial or (c) neutrophil population. (a-e) Data represent mean ± SD of three independent experiments.

The binding pattern of O86 antibodies differed between O86 strains due to differences in O-antigen length. Therefore, we monitored if binding correlates with antibody-mediated C3b deposition across different O86 isolates. Group 1 antibodies, which preferentially bind polymerised O-antigen chains deposited the highest level of C3b on the patient isolate, EcO86_2 and EcO86_3 (Fig. 5a, d, Fig. S4d-e). In contrast, Group 2 antibodies, which preferentially bind single-unit O-antigen chains, showed low C3b deposition on EcO86_2 and EcO86_3 (Fig. 5 a, d, Fig. S4d-e). However, on the EcO86_4 strain expressing only single-unit O-antigen chains, Group 2 antibodies mediated the highest levels of C3b deposition, consistent with their binding profile (Fig. 5d and Fig. S4f). The C3b deposition correlated with antibody binding across all isolates (Fig. 5e, Fig. S4g–i). However, low level of antibody binding was not sufficient for complement activation. An exception is UEc5 that binds to the patient isolate and EcO86_2 to a similar extent as UEc2 but does not trigger C3b deposition. These observations indicate that a threshold level of binding is required for C3b deposition. Above this threshold, increasing binding correlates with increased complement activation. In sum, antibody binding correlates with the level of complement activation on different *E. coli* O86 strains.

### Conversion to IgM can enhance MAC-dependent killing by O86 antibodies

Complement activation leads to formation of the MAC that can lead to bacterial killing. Since O86 antibodies showed distinct levels of binding and complement activation, we wondered if they would promote MAC-dependent killing in the same way. We first screened O86 isolates for serum sensitivity by incubating bacteria in NHS and monitored the influx of a membrane impermeable DNA dye (SYTOX), which is an established readout for bacterial killing (44,45). Incubation with NHS led to membrane damage of EcO86_2 and EcO86_4, in contrast to the patient isolate and EcO86_3 (Fig. 6a). Addition of MAC inhibitors blocked membrane damage, showing that MAC formation drives bacterial killing (Fig. 6a). To determine whether O86 antibodies induce MAC-mediated killing, we incubated EcO86_2 and EcO86_3 with each antibody in IgG and IgM-depleted serum (IgG/M-dNHS). IgG/M-dNHS was used instead of pre-adsorbed serum (O86-dNHS) to reduce membrane damage caused by residual antibodies in O86-dNHS (Fig. S5a). On EcO86_2 that expresses a polymerised O-antigen, Group 1 antibodies induced IM permeabilisation mainly at lower antibody concentrations (0.1–0.3 µg/ml) (Fig. 6b). Of the Group 2 antibodies, only UEc5 induced IM permeabilisation and this occurred only at a higher antibody concentration (Fig. 6b). In contrast, on EcO86_4 that expresses a single-unit O-antigen, Group 2 antibodies efficiently induced IM permeabilisation compared to Group 1 antibodies (Fig. 6c).

**Figure 6.**
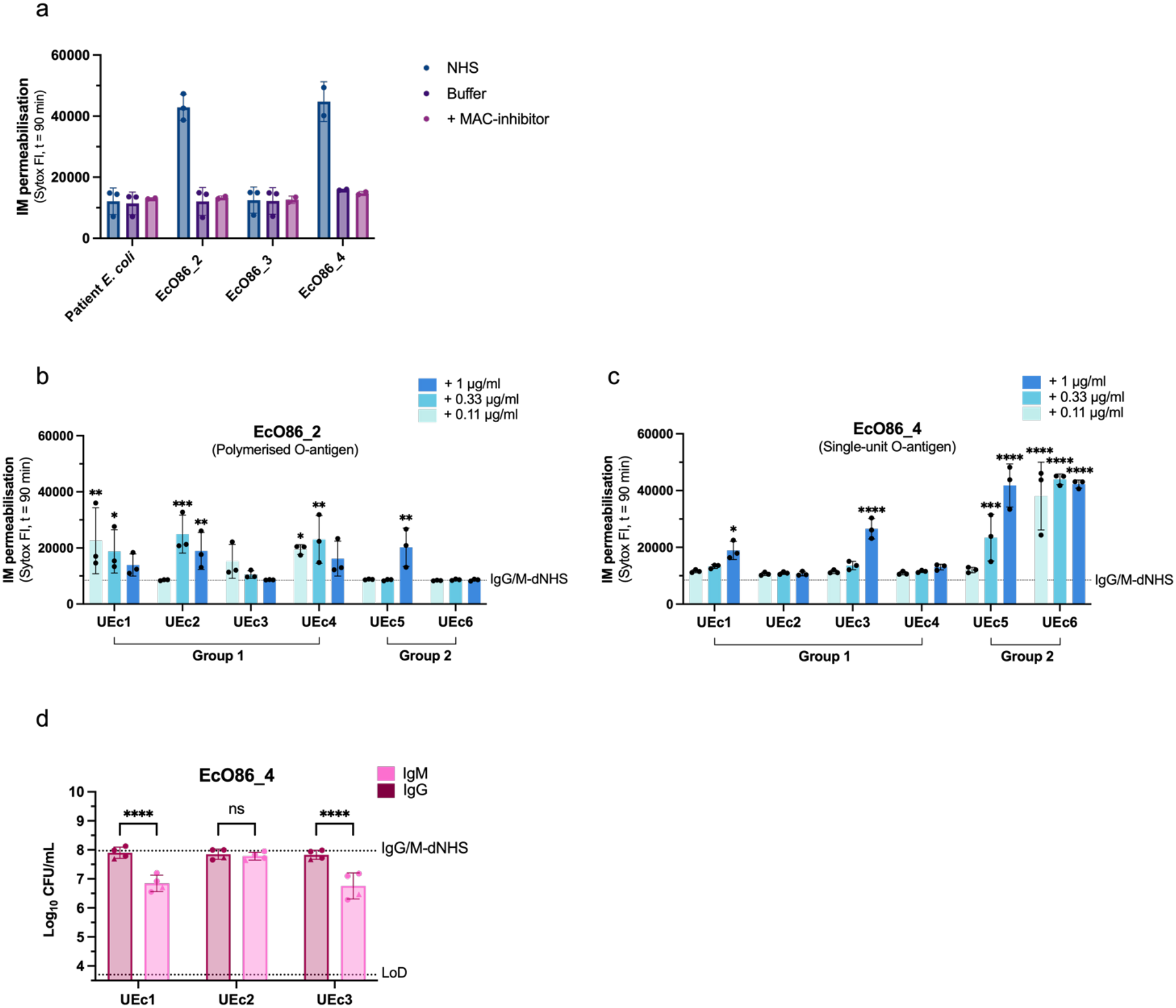
Converting IgG to IgM increases MAC-dependent killing of EcO86_4. (a) The patient E. coli isolate, EcO86_2, EcO86_3 and EcO86_4 were incubated in buffer or 3% NHS with or without MAC-inhibitors (6 µg/ml OmCI and 5 µg/ml Fab-HuIgG1-eculizumab) at 37 °C for 90 min. SYTOX fluorescence intensity at 90 min was detected as a readout for inner membrane permeabilisation of bacteria. (b) EcO86_2 or (c) EcO86_4 were incubated in 3% IgG/M-dNHS and a concentration range of UEc1-6 IgG. SYTOX fluorescence intensity after 90 min at 37 °C was detected. (d) EcO86_4 was incubated with 3% IgG/M-dNHS and 0.1 µg/ml UEc1, UEc2 or UEc3 as IgG or IgM at 37°C for 90 min. Serial dilutions of samples were pleated on LB agar to determine the number of CFUs. Bacterial viability is depicted as log-transformed CFU/ml values. Horizontal dotted lines represent the level of the IgG/M-dNHS control and the assay limit of detection (LoD). (a-e) Bars represent mean ± SD of (a) two or (b-d) three independent experiments. (b-c) Two-way ANOVA with Dunnett’s multiple comparisons tests were performed comparing each IgG concentration with the IgG/M-dNHS control (d) Two-way ANOVA with Šídák’s multiple comparisons tests were performed comparing each IgG with its matched IgM. Significant differences are indicated as *p<0.05, **p<0.01, ***p<0.001 and ****p<0.0001 or as nonsignificant (ns).

IgG conversion to IgM has been shown to increase MAC-mediated killing (25,46). Therefore, we investigated whether converting Group 1 antibodies to IgM would improve MAC-mediated killing on EcO86_4. IgM variants induced a marked increase in IM permeabilisation compared to IgGs in IgG/M-dNHS over time (Fig. S5b-d). Analysis of bacterial viability confirmed this for UEc1 and UEc3 IgMs, showing a 10-fold reduction in colony forming units (CFU) compared to IgG counterparts (Fig. 6d).

However, for UEc2 no improvement in bacterial killing was observed (Fig. 6d). The decrease in viability was not caused by antibody induced bacterial aggregation as the antibodies in the absence of serum did not decrease the number of CFUs (Fig. S5e, f). The increase in bacterial killing of UEc1 and UEc3 as IgM coincided with a strong increase in antibody binding and C3b deposition compared to their IgG counterpart (Fig. S5g, h).

Together, these data show that Group 2 IgG antibodies induce MAC-mediated killing potently on the single-unit expressing *E. coli* strain in contrast to Group 1 antibodies. Conversion of Group 1 antibodies to IgM increases binding, complement activation and subsequent MAC-dependent killing.

### Potent complement-activating IgGs reduce MAC-dependent killing of *E. coli* as C9 becomes limiting

We wondered why increasing concentrations of Group 1 antibodies decreased MAC-mediated killing of EcO86_2. We previously observed a similar effect for *Klebsiella pneumoniae* O2-specific antibodies, in which excessive complement activation impaired MAC formation and was rescued by C9 supplementation (47). We therefore tested whether a similar mechanism operates on *E. coli* strain EcO86_2. Bacteria were incubated with a serial dilution of antibody in IgG and IgM-depleted serum, with or without exogenous C9, and bacterial killing was measured by IM permeabilisation. Both IgG and IgM variants of Group 1 antibodies that strongly activated complement reduced MAC-dependent killing of EcO86_2 at increasing antibody concentrations (Fig. 7a-b, Fig. S6a). In contrast, more weakly activating antibodies (Group 2) on EcO86_2 showed no inhibition of killing and instead increased membrane permeabilisation upon increasing antibody concentrations (Fig. S6b). Supplementing C9 into serum restored IM permeabilisation on EcO86_2 for the potently activating antibodies (Group 1), whereas no difference was observed for Group 2 antibodies (Fig. 7a-b, Fig. S6a-b). Together, these findings show that potent complement-activating antibodies can inhibit killing of *E. coli*, which can be rescued by C9 supplementation.

**Figure 7.**
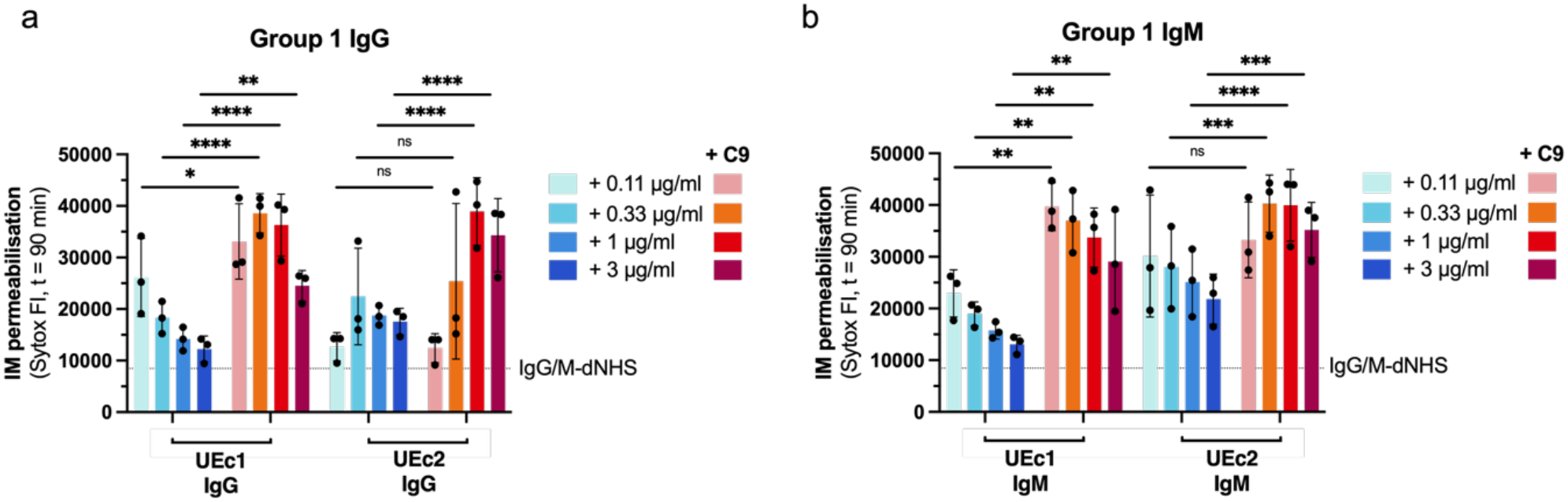
Supplementing C3 can restore MAC-dependent killing of EcO862. (a-b) EcO86_2 was incubated in 3% IgG/M-dNHS with a concentration range of the Group 1 antibodies UEc1 and UEc2 as (a) IgG or (b) IgM, with or without 560 nM C9, at 37 °C for 90 min. SYTOX fluorescence intensity at 90 min was detected as a readout for inner membrane permeabilisation of EcO86_2. The horizontal dotted line represents the 3% IgG/M-dNHS control. Bars represent mean ± SD of three independent experiments. Two-way ANOVA with Šídák’s multiple comparisons tests were performed comparing conditions with and without supplemented C9. Significant differences are indicated as *p<0.05, **p<0.01, ***p<0.001 and ****p<0.0001 or nonsignificant (ns).

## Discussion

*E. coli* ranks among the leading causes of community-acquired bacteraemia worldwide (48). Rising antibiotic resistance has renewed interest in mAbs as an alternative therapy. However, which antibodies induce complement activation and killing of *E. coli* remains an open question. To address this, we screened a patient recovering from bacteraemia for bacterium-specific antibodies and subsequently selected patient bacterium-specific memory B cells to isolate a variety of antibodies against *E. coli.* We identified 40 unique mAbs and demonstrate that all antibodies target the O86-antigen. We show that the capacity to drive antibody-mediated complement activation and MAC-dependent killing on different *E. coli* strains depends on antibody specificity.

Isolate-specific serology has been described for decades, and the antibody response is largely directed at the O-antigen (1). Patients with *E. coli* infections respond mainly to the O-antigen of their own infecting *E. coli* strain rather than to other serotypes (24,49,50). Those studies measured bulk serum reactivity, while the bacterium-specific B cell repertoire that we identified extends this to patient-derived mAb clones. We show that all 40 unique memory B cell-derived clones target the O-antigen. The patient’s polyclonal serum response shows the same pattern, with most bacterium-specific antibodies directed against the O-antigen. Serum antibodies and memory B cell BCRs represent distinct humoral readouts: circulating IgG reflects the integrated output of long-lived plasma cells that were generated during earlier immune responses, whereas the memory B cell repertoire reflects antigen-experienced BCRs that mostly remain in secondary lymphoid tissues until antigen re-exposure drives their activation and differentiation (51). Serum antibody levels and the frequency of antigen-specific memory B cells are therefore not inherently linked (51–53). In this patient, however, the two readouts converge on the same specificity. The O-antigen dominates both the serum response and the memory B cell repertoire, suggesting that serological profiling can identify the dominant specificity of the *E. coli* memory B cell response.

Convalescent serum antibodies from this patient bound *E. coli* O-antigen mutant, so antibodies against other surface targets circulate without appearing among our mAb clones. This can be explained by the approach we used for our study. We sorted memory B cells using intact bacteria and measured binding to whole bacteria by flow cytometry, so we could only recover antibodies against epitopes accessible on the bacterial surface. Long O-antigen chains shield structures lying closer to the outer membrane, as shown by anti-porin antibodies being blocked by intact O-antigen Gram-negative bacteria (54,55). Outer membrane proteins and other structures beneath the O-antigen would therefore be poorly accessible, which may explain why we did not recover any clones against these structures. A study that used a similar approach against *K. pneumoniae* recovered both capsule- and O-antigen-specific clones (33) We did not retrieve any capsule-specific antibodies in this study. This might be explained by a lack of capsule expression of the patient isolate, since *E. coli* does not always express capsule (56) and *K. pneumoniae* expresses it more consistently (57). We sampled one patient infected with one O86 strain, and whether O-antigen dominance spanning the full sorted clonal repertoire, extends to other serotypes and patients requires further testing.

We show a difference in epitope-target between Group 1 and Group 2 antibodies. This difference corresponds to the pattern of binding across four O86 isolates. Group 1 antibodies bound most strongly to strains with a polymerised O-antigen and Group 2 to a single-unit O-antigen strain. Similar findings have been described with anti-O25b mAbs, that target the most prevalent *E. coli* serotype. An anti-O25b mAb showed a distinct binding pattern across *E. coli* ST131 O25b isolates which was attributed to differences in O-antigen amount, structure or chain length (58). No antibody binding was observed to *E. coli* O25b strains that expressed short or single-unit O-antigen, indicating that antibody binding can be lost in strains expressing short or single-unit O-antigen in other serotypes (58). A follow-up study showed that binding differences amongst O25b mAbs reflect recognition of different O-antigen repeat units. Some mAbs required at least two repeat units, while another mAb recognised a single repeat unit (59). Human antibodies against the *K. pneumoniae* O3 antigen also discriminate between related structures. They differed in reactivity towards O3 and in cross-reactivity to O3b and O5, which resemble O3 but differ in repeat unit length, linkage type or mannose composition (60). Our data extend these observations to O86, where patient-derived antibodies also recognise distinct O-antigen epitopes.

Differences in binding between Group 1 and Group 2 antibodies translated into differences in complement activation, complement-dependent killing and phagocytosis. Differences in repeat unit recognition between anti-O25b mAbs likewise corresponded to differences in phagocytosis and complement-dependent cytotoxicity (59). *K. pneumoniae* O3 antibodies that recognised distinct epitopes also differed in complement-dependent bactericidal activity, opsonophagocytosis and protection in a mouse bacteraemia model (60). Many *K. pneumoniae* strains and *E. coli* isolates resist MAC-dependent killing (61,62). Therefore, opsonophagocytosis may represent an important protective mechanism against MAC-resistant strains *in vivo*. Antibodies recognising the O-antigen of *E. coli* protect in murine bacteraemia models by stimulating phagocytosis (63,64). All five O86 antibodies that we found activated complement, also induced complement-mediated phagocytosis of the patient isolate. These findings suggest that O-antigen presentation on the bacterial surface, including chain length, determines how well each epitope translates into functional activity.

We cannot attribute the differences in binding and complement activation between Group 1 and Group 2 antibodies across *E. coli* isolates in this study to chain length alone. The unrelated clinical strains that we tested can differ in O-antigen chain-length distribution, O-antigen polymerisation type (α/β) (65), capsule expression and LPS core type. An isogenic panel of *wzz* and *fepE* variants, together with a *wzy* mutant carrying a single O-unit would test the role of the O-antigen length in a direct way (66). Screening additional O86-expressing clinical isolates with different O-antigen lengths could help further define the specificity of Group 1 and 2 antibodies. Recognition of different O-antigen lengths by antibodies is important to design vaccine strategies. Previous studies (58–60) in combination with our findings supports the design of current multivalent bioconjugate vaccines in development. Current bioconjugate vaccines are heterogeneous but predominantly contain an average of 10–20 O-antigen repeats per polysaccharide (67). The patient that we analysed was infected with a strain that predominantly displays long O-antigen chains and this induced an antibody repertoire targeting both short and long O86-antigen. A predominantly long-chain immunogen can therefore raise antibodies that recognise both short and long chain lengths within a serotype.

We found that IgG binding correlates with complement activation for all antibodies across the four clinical isolates. This is consistent with the exponential relationship between binding and complement activation reported with anti-*α*Gal IgGs on O86-expressing strains and on pig red blood cells which both contain a mimicking epitope of *α*Gal (68). Antibodies in our study differ in epitope to the *α*Gal IgGs since neither antibody group bound to typed human red blood cells which contain the *α*Gal antigen. One exception to the correlation between antibody binding and complement activation was UEc5 which bound the patient isolate comparably to UEc2 yet failed to activate complement. This might be explained by UEc5 not being able to oligomerise, which is required for efficient complement activation. Whether a bound IgG can oligomerise depends on epitope geometry, spacing, and orientation, not only on how much antibody is present (69). This finding is consistent with some *K. pneumoniae* O-antigen antibodies that fail to activate complement despite strong binding (33). These findings show that binding is necessary but not always sufficient for complement activation.

Converting Group 1 antibodies to IgM increased binding efficiency to an O86-expressing strain with single-unit O-antigen. This could be explained by IgM having ten Fab arms, instead of IgG having two Fab arms (70). This suggests that testing antibodies as IgM may offer a benefit of identifying antibodies with lower affinity. We found that increased binding of IgM also enhanced C3b deposition and MAC-dependent killing. Previous findings showed that although IgG and IgM bound an engineered antigen on *E. coli* similarly, conversion to IgM improved complement deposition and MAC-dependent killing (25).

This suggests that in addition to increased avidity, the pre-assembled IgM pentamer can improve complement deposition and MAC-dependent killing on *E. coli*.

Potent complement activation by Group 1 antibodies paradoxically reduced MAC-dependent killing of a serum-sensitive *E. coli* strain at increasing antibody concentrations, which was restored by supplementing exogenous C9. This mirrors the mechanism we recently demonstrated for *K. pneumoniae*, where excessive C5 conversion generated high levels of incomplete MAC pores. This leads to C9 depletion and thereby it prevents the formation of functional MAC pores (47). Polymerised C9 has been shown to be required to kill *E. coli* (11,71). These findings might have important implications in certain conditions. Serum bactericidal assays that show a hook curve at high antibody concentrations may be caused by C9 depletion rather than loss of antibody function (33,47). We speculate that the same limitation may arise during infection when C9 is scarce. Neonates carry naturally low C9, and supplementing C9 increases the bactericidal capacity of neonatal serum against multiple pathogenic *E. coli* isolates (72,73). Similarly, C9 supplementation restores mAb-driven killing of *K. pneumoniae* in neonatal plasma (47). A therapeutic antibody selected for maximal complement activation may therefore decrease MAC-dependent killing in a neonate compared to adults.

In conclusion, our study provides new insights into the mechanisms behind potent complement-activating antibodies against *E. coli* clinical isolates. We identified 40 unique mAbs against *E. coli* O86-antigen and demonstrated that antibody-mediated complement activation and MAC-dependent killing on different *E. coli* clinical isolates depends on antibody specificity and isotype. These findings may contribute to the development of antibodies against Gram-negative bacteria and aid in the interpretation of bactericidal assays to determine effectivity of antibodies.

## Materials and methods

### Ethics

The Medical Ethics Committee of the University Medical Centre Utrecht (UMC Utrecht) approved collection of adult blood from healthy volunteers (METC protocol 07-125/C, approved 1 March 2010). The Institutional Review Board of UMC Utrecht approved collection of blood and *E. coli* isolates from bacteraemia patients (METC protocol 19/495). All donors gave written informed consent following the principles of the Declaration of Helsinki.

### Reagents and buffers

Phosphate-buffered saline (PBS) was prepared in-house unless stated otherwise. RPMI (ThermoFisher) was supplemented with 0.05% human serum albumin (HSA, Sanquin) (RPMI buffer) was used in all experiments, unless stated otherwise.

### Serum and inhibitors

Normal human serum (NHS) was prepared as described previously (74). In brief, blood was allowed to clot and centrifuged to separate serum from the cellular fraction. Serum from 15–20 donors were then pooled and stored at −70 °C.

We prepared serum depleted of IgG and IgM (IgG/M-dNHS) as described previously with some modifications (75). Briefly, we treated NHS with 2.5 mM EDTA and 1 M NaCl and filtered it through a 0.2 µm filter. We then passed the serum over a 10 mL POROS CaptureSelect IgM-XL Affinity Matrix (ThermoScientific) connected in series with a 5 mL HiTrap Protein G High Performance column (Cytiva) on an ÄKTA Pure system (Cytiva). The flow-through was collected as IgG/M-dNHS. We buffer-exchanged the serum and restored divalent ion levels using 20 mM Hepes, 140 mM NaCl, 0.5 mM CaCl2 and 0.25 mM MgCl2 at pH 7.4. We pooled the buffer-exchanged serum and stored it at −70°C.

Preadsorbed serum (O86-dNHS) was prepared as described previously (76). In brief, ice-cold NHS was incubated with the patient strain, EcO86_2, EcO86_3 and EcO86_4 to remove strain-specific antibodies without affecting complement activity. Bacteria were pelleted by centrifugation, and preadsorbed serum was recovered. Three rounds of depletion were performed followed by a filtration step.

Patient serum from an *E. coli* bacteraemia patient was collected at UMC Utrecht, as mentioned previously. Peripheral blood was obtained 87 days after the first positive *E. coli* blood culture and each sample was processed within one hour of the blood draw. Serum tubes were centrifuged for 10 min at 3,000 rpm at 4 °C, then aliquoted and stored at −70 °C. Peripheral blood mononuclear cells (PBMCs) were isolated using Ficoll and were directly frozen at −70 °C.

FLIPr-like was expressed in *E. coli* as previously described (77). OmCI and C1qNb75 were expressed as His-tagged proteins in Expi293F cells in-house and purified on a HisTrap column (Cytiva) as described previously (78). We generated the anti-eculizumab Fab (Fab-HuIgG1-eculizumab) in-house using the sequence from patent WO2017044811A1. We cloned and expressed the Fab as described for the full-length mAbs, except that the Fab heavy chain ends at 211-VEPKSC-216, followed by a flexible linker (GGGGS) and the sequence LPETGHHHHHH (His-tag) at the C-terminus.

### Bacterial strains

*E. coli* clinical isolates were obtained from the corresponding bacteraemia patients through the clinical microbiology department of UMC Utrecht at the time of initial bacteraemia diagnosis. Isolates were received on blood agar plates, grown in lysogeny broth (LB) and stored as glycerol stocks at −70 °C. *K. pneumoniae* isolates were obtained as previously described (18).

Antibiotic-resistance genes, capsule, LPS core type and O-antigen of the *E. coli* isolates were typed from whole-genome sequencing data using LPSTyper (79) and Pathogenwatch online tools (v86) (80). Table S2 summarises the strains used in this study. Whole-genome sequencing (WGS) of *E. coli* genomic DNA was performed using Illumina paired-end sequencing (Illumina Inc). From the WGS assemblies, we analysed LPS core type using LPSTyper (79), and determined O/H/K-genotype, MLST, and antibiotic-resistance genes using the tools integrated in Pathogenwatch (v86) (80).

### Bacterial culture

*E. coli* strains were cultured on LB agar (1.5%) plates at 37 °C. Single colonies were picked and grown overnight in LB at 37 °C, shaking (600 rpm). Fluorescent or *waaL*-KO bacteria were grown similarly but on LB agar plates and LB supplemented with antibiotics (50 µg/ml kanamycin or 30 µg/ml gentamicin). The next day, bacteria were subcultured (1:100) in fresh LB medium and grown to OD600=0.4-0.6. Bacteria were washed twice in RPMI buffer by centrifugation (3500 rpm, 2 min) and resuspended to the indicated concentration in RPMI buffer.

### Generation of fluorescent and O-antigen-deficient bacteria

Fluorescent and mutant strains were generated as described previously (33), with the following changes. To generate fluorescent strains, the constitutively expressed plasmids pULTRA-RFP, pUMS-GFP or pUMS-smURFP were electroporated into electrocompetent bacteria (81). pUMS-smuRFP plasmid was generated by replacing GFP with smURFP (small ultra-red fluorescent protein) in the pUMS-GFP plasmid (82). Transformed strains were selected using 30 µg/ml gentamicin (pULTRA-RFP) or 50 µg/ml kanamycin (pUMS-GFP and pUMS-smURFP).

O-antigen ligase (*waaL/rfaL*) knockout was generated using the lambda Red method (83). Briefly, we designed primers with 50 bp flanking regions up and downstream of *waaL* gene: *waaL*_KO_For:AGAGGTCATTCATAATTGGTTTGAATAAATAAAAAGGCCGCATTATGCAGCTAGTGAGCTCATGCATGATCG. *waaL*_KO_REV:CAAAATTTAAATCTTGAAATAATAACCAATAAGTTGACATCGGAGATAAGCGAATTGGGGATCTTGAAGTACC

The flanking sequences were fused to primers that amplified a gentamicin resistance cassette (underlined), replacing the *waaL* gene with a gentamicin-resistance cassette by homologous recombination. Purified PCR products were electroporated into the electrocompetent *E.* coli cells containing the pREDKI vector (84). Gentamycin-resistant colonies were picked and analysed by PCR to confirm the deletion by PCR.

### B cell selection and single-cell sorting

Freshly cultured GFP- and smURFP/RFP-expressing bacteria were cultured and counted by flow cytometry. Patient PBMCs were thawed in RPMI with 10% FCS, counted by flow cytometry (MACSQuant) and washed by centrifugation. B cell count was assumed to be 10% of the PBMCs. Patient B cells were then stained with bacteria at a multiplicity of infection (MOI) of 0.05 alongside B cell phenotyping antibody panels, with antibodies for each sort listed in Table S3, for 30 min at 4 °C with shaking (200 rpm). B cells were washed and dead cells were stained using a 1:40 dilution of SYTOX AADvance (R73137, Invitrogen) directly before measurement. Washing and dilutions were performed in DPBS with 3% FCS.

Two sorts were performed on a MA900 cell-sorter (Sony) which differed only in their selection of *E. coli*-specific B cells. Both sorts used the same initial gating strategy, an FSC/SSC gate for B cells followed by a singlet gate. Sort 1 then gated on CD19-positive B cells followed by gate for single and double-bacterium-positive (GFP and RFP) B cells. Sort 2 instead gated on IgG- and IgM-positive B cells followed by double-bacterium-positive (GFP and smURFP) B cells. *E. coli*-specific B cells were then single-cell sorted into 96-well PCR plates containing 10 µl lysis buffer (10 mM Tris pH 8 with 1 U/µl RNAsin Plus RNase inhibitor (N2613, Promega)), sealed and stored at −70 °C until further use. B cell origin of antibodies was determined using index sorting on MA900 cell-sorter (Sony).

### Antibody cloning, expression and purification

Purified IgG1 antibodies were cloned, expressed as described previously (33) and purified IgM antibodies were generated similarly with the following changes. In the RT-PCR, an additional reverse primer H1M_Rev_Cµ_CH1, (GGGAATTCTCACAGGAGACGA) was added to also amplify VH and VL from the sorted IgM-positive B cells. To generate IgG1 antibodies, a second PCR was performed for amplification of heavy and light chains separately using input from the RT-PCR and a mixture of primers containing sequence overhangs required for cloning of VH and VL into pcDNA3.4 vectors carrying the constant regions of IgG1. To generate IgM antibodies, an additional PCR was performed with primers that allowed ligation of VH and VL regions to pcDNA3.4 vectors containing constant regions of IgM (originally subcloned from pFUSE-CHIg-hM, pFUSE2-CHIg-hK and pFUSE2-CLIg-hL2, InvivoGen) (25) . Cloning of heavy and light chain amplicons into IgG1 and IgM vectors was performed separately via Gibson assembly followed by transformation to competent *E. coli* Top10F’ cells and selection of heavy and light chain expression vectors by kanamycin or ampicillin, respectively. Plasmids for IgG1 antibodies were isolated using Zyppy™-96 Plasmid Miniprep (D4041, Zymo research) and plasmids for IgM antibodies were isolated using the NucleoSpin 96 Plasmid (740625.4, Machery-Nagel). Heavy chain and light chain plasmids were transfected into Expi293F cells (ThermoFisher Scientific) for IgG production. For IgM production, a plasmid coding for J-chain was additionally added as previously described (25). Single colonies were selected to obtain clonal plasmids. Clonal plasmids were isolated and the VH and VL sequences were analysed using Sanger sequencing (Table S1). For antibody isolation, Expi293F cells were transfected with heavy and light chain plasmid. After five days of culture, supernatants were collected and purified using an ÄKTA Pure system (GE Healthcare) with a HiTrap Protein A High Performance column (GE Healthcare) for IgG, or a POROS CaptureSelect IgM-XL Affinity Matrix (ThermoScientific) for IgM. Finally, all IgG mAbs were isolated on a Superdex 200 Increase 10/300 GL and IgM mAbs on a Superose 6 Increase 10/300 GL to ≥95% purity. Antibodies were stored at 4°C.

### Antibody sequence analysis

Immunoglobulin gene usage, somatic hypermutation and clonal relatedness were determined as described previously (33), using IgBLAST (release 1.20.0, NCBI, https://www.ncbi.nlm.nih.gov/igblast/) with default settings. In brief, heavy and light chain sequences were aligned to their closest germline sequences and somatic hypermutations between framework regions 1 and 3 were counted. Deletions and insertions were counted as one mutation. Somatic hypermutation rate (SHM) was calculated by diving the number of SHM by the nucleotide length of the variable region. Clonally related sequences were grouped by their IGHV and IGHL CDR3 sequence. CDR3 amino acid sequence alignments and phylogenetic tree plots were generated by running a pipeline on Phylogeny v2.0 (Dereeper et. On Phylogeny, sequence alignment was computed by Mafft v7.526(85), alignment trimming was done using ClipKit v2.11.4 (86) and phylogenetic tree inference was performed with IQ-Tree v2.4.0(87).

### Generation and antibody binding to the O86 glycoconjugate

O86 glycoconjugate was produced similarly to described previously (42). Plasmids used for the O86 glycoconjugate expression (pMAF10, pWA2) were kindly provided by Robert Feldman (Washington, USA). In brief, PglB (pMAF10) and AcrA-GGGGS-LPETGG-His (an adjusted pWA2 construct, in which AcrA also contains a GGGGS linker and a LPETG site upstream the HIS-tag) were introduced into the electrocompetent *waaL*-KO patient strain. Expression was induced overnight with 0.2% arabinose at 37°C, in the presence of antibiotics to retain the introduced plasmids. Cells were harvested by centrifugation, and periplasmic extracts were obtained by lysozyme osmotic shock treatment. Therefore, the cells were treated for 1 h in 30 mM Tris-HCl pH 8.5 with sucrose (20% w/v), 1 mM EDTA and 1 mg/ml lysozyme (Sigma) on ice. Lysate was centrifuged to collect periplasmic proteins in the supernatant, followed by dialysis to 50 mM Tris pH 7.5 with 150 mM NaCl. The His-tagged O86 glycoconjugate (O86-AcrA-LPETGG-His) was subsequently purified using a HisTrap column (GE Healthcare). The bioconjugate was biotinylated via sortagging as described previously (18) .

### Antibody and C1q binding

Freshly cultured and washed bacteria (OD600 0.05; ∼ 5 × 10⁷ bacteria/ml) were incubated with the indicated antibody or 2/3% cell supernatant diluted in RPMI buffer for 30 min at 4 °C with shaking (600 rpm). For C1q binding assays, 2.5% serum equivalent (4.3 nM) of purified C1 (Complement Technology) was also added in the first incubation step. Bacteria were then washed by centrifugation (3,500 rpm, 5 min, 4 °C) and resuspended in one of the following secondary antibodies, as indicated, 1 µg/ml goat F(ab′)2 anti-human kappa-AF647 (2062-31, Southern Biotech), 2 µg/ml goat anti-human IgG-AF647 (2040-31, Southern Biotech), or 2 µg/ml goat anti-human IgM-AF647 (2020-31, Southern Biotech), or 5 µg/ml rabbit anti-human C1q-FITC (Dako) for 30 min at 4 °C with shaking (600 rpm). Bacteria were washed by centrifugation (3500 rpm for 5 min at 4°C) and resuspended in RPMI buffer or fixed in 1% paraformaldehyde to ∼5 × 10⁶ bacteria/ml. Fluorescence was detected by flow cytometry.

For O86 glycoconjugate binding assays, His-tagged O86 glycoconjugate was loaded on magnetic cobalt-NTA beads (Dynabeads^TM^, 10104D, Invitrogen). Beads were washed twice by placement on magnet for 2 min in PBS supplemented with 0.1% bovine serum albumin and 0.05% Tween (PBS 0.1% BSA 0.05% Tween). For antibody binding, the protocol was the same as bacteria, except that beads were washed on a magnet for 2 min with PBS 0.1% BSA 0.05% Tween.

### C3b deposition assay

Freshly cultured and washed bacteria (final OD600 0.05; ∼5 × 10⁷ bacteria/ml) were incubated in 1% O86-dNHS with the indicated antibody concentrations or RPMI buffer for 30 min at 37°C shaking (600 rpm). Bacteria were washed by centrifugation (3500 rpm for 5 min at 4°C) and resuspended in mouse anti-C3b-AF647 (bH6, produced in-house (88)) incubated for 30 min at 4°C shaking (600 rpm). Bacteria were washed again, fixed in 1% paraformaldehyde to ∼5 x 10^6^ bacteria/ml and fluorescence was detected via flow cytometry.

### LPS O-antigen western blot and silver staining

Bacterial lysates were prepared for SDS-PAGE as described previously (11). Briefly, bacteria were scraped from blood agar plates or cultured to mid-log in LB medium, resuspended in PBS and heat-inactivated at 56°C for 60 minutes. Cell pellets were next digested with 400 μg/ml proteinase K for 90 minutes and diluted in 2x Laemli buffer with 0.7 M beta-mercaptoethanol. O86 glycoconjugate was prepared for SDS-PAGE by dilution in 2x Laemli buffer with 0.7 M beta-mercaptoethanol. Samples were separated by SDS-PAGE on a NuPAGE gel (4-12% BisTris, Invitrogen) or a Mini-PROTEAN TGX Gel (4-20% Tris-glycine gel, Biorad). *E. coli* strains’ LPS O-antigen was visualised by silver staining as described previously (11).

Bacteria lysates and O86 glycoconjugate samples were used to assess antibody binding to LPS by western blot as described previously (33). In brief, samples were separated by SDS-PAGE, transferred to a 0.2 µm PVDF membrane (Bio-Rad) and blocked overnight with 4% ELK (dried skim milk, Campina) diluted in PBS supplemented with 0.05% Tween 20 (PBS/Tw) at 4°C. The membrane was incubated with 1 µg/ml of the indicated antibody for 1 h at room temperature, followed by incubation with goat-anti-human-IgG HRP-conjugated secondary antibody at room temperature. The membrane was then developed with chemiluminescent detection and imaged using ChemiDoc MP Imaging System (Bio-Rad). The membrane was washed three times with PBS/Tw in between steps and antibodies were diluted in in 1% ELK in PBS/Tw.

### Inner membrane permeabilisation assay and bacteria viability

Freshly cultured and washed bacteria (final OD600 0.05; ∼5 × 10⁷ bacteria/ml) were incubated with the indicated antibody, 3% IgG/M-dNHS and 1 µM SYTOX Green nucleic acid stain (Invitrogen) at 37 °C in a FLUOstar Omega plate reader (BMG Labtech) for 90 min. Where indicated, serum was supplemented with excess C9 (560 nM) and MAC-inhibitors (6 µg/ml OmCI and 5 µg/ml Fab-HuIgG1-eculizumab). SYTOX Green fluorescence was measured every 90 s (excitation 484 ± 15 nm, emission 527 ± 20 nm, gain 1,000).

Bacterial viability was determined directly after the 90 min of measuring inner membrane permeabilisation. Samples from the plate reader were diluted 100-fold in PBS, followed by serial 10-fold dilutions in PBS, and spotted in duplicate on LB agar plates. Plates were incubated overnight at 37 °C and colony-forming units were counted the next day to determine the bacterial concentration (CFU/ml).

### Biolayer interferometry

Biolayer interferometry was performed on a Gator instrument (ProbeLife, SN GA00092) with SMAP (streptavidin) probes (Gator PN 160011). Eight streptavidin biosensors were prepped by a 300 s baseline in PBS with 0.5 mM CaCl2 and 0.25 mM MgCl2 (PBS+). Then, seven streptavidin biosensors were loaded with 5 µg/ml biotinylated O86 glycoconjugate for 600 s and one biosensor was left uncoated. Each cycle began with a 300 s baseline in PBS+. Then association of antibodies to the glycoconjugate-coated biosensors was measured for 1800 s. As a control, glycoconjugate-coated and uncoated biosensors were dipped in PBS+. Then, dissociation was measured by dipping biosensors in fresh PBS+ for 3600 s, followed by regeneration of biosensors in glycine (pH 2) for 30 s. The first cycle measured association and dissociation at 5.3 µg/ml antibody. The following cycles antibody concentrations were increased in 1.5-fold steps (5.3, 7.9, 11.9 µg/ml and so on) up to 60 µg/ml in the final cycle. Each subsequent cycle measured association of the same antibody to the same sensor, to reduce cross-contamination between antibodies after regeneration.

### Surface plasmon resonance

Surface plasmon resonance with a SPRi platform (IBIS MX96, IBIS Technologies B.V.) was performed to assess mAb binding to red blood cells as described previously (89,90). O86 antibodies were covalently coupled to a sensor. As a positive control for antibody binding to D-positive red blood cells, anti-D (PK1, clone P3X61, human IgM) were also coupled to a sensor, which was generated and produced in-house as described previously (89) . In brief, typed-red blood cells were injected over the antibody-coupled sensor and binding was monitored in real time as a change in the resonance signal with sensor surfaces being regenerated in the between cycles.

### Phagocytosis

Human neutrophils were isolated by density gradient as described previously (91). The concentration of freshly cultured and washed GFP-expressing *E. coli* was determined by flow cytometry (MACSQuant). For phagocytosis, 7.5 × 10⁵ GFP-expressing bacteria was incubated with antibody and, where indicated, 1% O86-dNHS and FLIPr-like (FcγR antagonist,10 µg/ml) diluted in RPMI buffer for 15 min at 37 °C with shaking (600 rpm). Then, 7.5 × 10⁴ human neutrophils were added and incubated for another 15 min at 37 °C with shaking (600 rpm). Reaction was stopped by fixing samples with ice-cold 1% paraformaldehyde. Phagocytosis was measured by flow cytometry.

### Flow cytometry, data analysis and statistics

Flow cytometry data was acquired on a MACS Quant X (Miltenyi Biotec), FACS Verse (BD Biosciences), and MA900 (Sony) and analysed in FlowJo v10. Bacteria were gated on FSC and SSC. Data were analysed using GraphPad Prism v9.4.1 (458) and Microsoft Excel v16.87. Statistical analyses are specified in the figure legends.

## Acknowledgements

The authors would like to thank Henny Ophorst for the inclusion of patients into the study and coordinating patient material collection. We also want to thank Marije van’t Wout and Lisette Scheepmaker for providing help with patient PBMC isolation and staining with antibody markers. We would like to acknowledge Piet Aerts and Ingrid Brak-Boer for isolating antibodies and generating IgG and IgM-depleted serum. We would like to thank Robert Feldman (Washington, USA) for kindly providing us with the plasmids used for the O86 glycoconjugate expression (pMAF10, pWA2). Additionally, we would like to thank the patients who consented to donating blood and bacteria samples for this study.

## Supporting information

Figure S1. Antibodies selected from dual-positive E. coli B cells are diverse and somatically mutated.

Figure S2. Aggregation and binding of UEc antibodies that target the O86 antigen.

Figure S3. LPS profiles of O86 glycoconjugate by UEc IgGs.

Figure S4. Antibody binding correlates with complement activation and phagocytosis across O86 isolates.

Figure S5. Converting IgG to IgM increases MAC-dependent killing of EcO86_4.

Figure S6. MAC-dependent killing of E. coli depends on antibody and supplementing C9.

Table S1. Antibody B cell origin, sequences and genotype

Table S2. Bacterial strains used in this study.

Table S3. B cell phenotyping antibody markers

